# Efficient solid-state NMR experiments for the determination of relaxation rate constants in proteins

**DOI:** 10.64898/2026.12.04.771331

**Authors:** Carl Öster, Göran Carlström, Natalja Erdmann, Sascha Lange, Mikael Akke, Adam Lange

## Abstract

Solid-state NMR can, in principle, provide detailed dynamics information on a wide range of time scales for proteins, regardless of size. However, due to limitations in sensitivity and resolution, detailed characterization of protein dynamics is often prohibited in membrane proteins and other biologically interesting systems. Here we show that the accordion approach that combines two independent time evolution periods into one indirectly detected dimension, is suitable for site-specific measurements of solid-state NMR relaxation rate constants. Combining accordion with non-uniform sampling leads to a time saving factor of, at least, one order of magnitude compared to the conventional approach. The approach is evaluated on model systems and applied to a transmembrane potassium-selective ion channel, MthK, where we show that 3D spectra suitable for the determination of relaxation rate constants can be recorded in a reasonable time frame (a few days of measurements instead of weeks or even months). We anticipate that this approach will unlock dynamics characterization by solid-state NMR in membrane proteins and other challenging systems, where this type of data is currently not easily accessible.

## Introduction

Information on dynamics is important for the understanding of many biophysical processes. NMR is a powerful method for the characterization of protein dynamics on a wide range of time scales. One important aspect for characterizing protein dynamics is the measurement of relaxation rates (*R*_*1*_, *R*_*2*_, *R*_*1*ρ_) that report on ps-ms motion. In liquid-state NMR, the overall tumbling dominates the relaxation rates at ns time scales, limiting the range of time scales that can be accessed by relaxation measurements. In solid-state NMR, however, the absence of molecular tumbling means that motions on the entire range of time scales are accessible. Site-specific relaxation rates suitable for detailed dynamics characterization of proteins can be determined by solid-state NMR experiments, provided that sufficiently fast magic angle spinning (MAS) rates and/or appropriate isotope labelling schemes are applied.^1–9^ However, many interesting systems that are suitable for solid-state NMR analysis, e.g. membrane proteins, suffer from limited sensitivity and spectral resolution. The former necessitates extensive signal averaging, whereas the latter often requires three-dimensional experiments to resolve individual resonances. Both factors substantially increase acquisition times, making conventional relaxation measurements particularly demanding because the full experiment must be repeated for each relaxation delay. As a result, detailed characterization of dynamics can become prohibitively time-consuming. Despite these challenges, several studies of membrane proteins have demonstrated that relaxation rate measurements can provide valuable insights into biological function, ^10–16^ although such analysis have generally been restricted to the limited number of residues that can be resolved in 2D spectra.

Here, we address these challenges by implementing accordion relaxation experiments in the framework of 2D and 3D solid-state NMR spectra, thereby enabling relaxation rate measurements from only a pair of spectra, rather than a series of spectra with varying relaxation delays. We evaluate the accordion approach in ^1^H and ^13^C detected solid-state NMR experiments at 55 kHz MAS on two model systems: a tripeptide Met-Leu-Phe (MLF) and the chicken α-spectrin Src-homology 3 (SH3) domain. We then show that accurate relaxation rates can be determined using 2D and 3D spectra in a reasonable time frame on the transmembrane potassium-selective ion channel, MthK, leading to unique insights into dynamic aspects of its selectivity filter.

## Results

### Multi-dimensional accordion relaxation experiments for solid-state NMR

Figure 1A shows a pulse sequence used for the determination of ^15^N *R*_*1*_ (*R*_*1*_ = 1 / *T*_*1*_) relaxation rate constants of a solid sample. In the conventional approach, 8-10 2D (or 3D) spectra are recorded with different values of the *T*_*1*_ relaxation time (τ_R_), chosen so that the relaxation curve (Fig. 1B, middle column) is suitably sampled. The peak intensities are then extracted and fitted to an exponentially decaying function. In addition to the long experimental time required for such measurements in the solid-state, it can be challenging to accurately extract peak intensities due to the broad lines often observed in solid-state NMR spectra. Non-uniform sampling (NUS) can generally not be applied, due to challenges in obtaining reliable intensities from reconstructed spectra. In this manuscript we show that by using the accordion approach^17^, originally developed for liquid-state NMR, we are able to speed up the determination of relaxation parameters by a factor of 4-5. Further time saving is achieved by combining accordion with NUS.^18,19^ In accordion experiments, the relaxation delay is changed together with the delay for chemical shift evolution during an indirect evolution period. We use the forward-reverse accordion approach^20^, in which two spectra are recorded for each relaxation rate. In the forward accordion experiment, the relaxation delay is incremented with the chemical shift evolution period. In the reverse experiment, the relaxation delay is decremented when the chemical shift evolution delay is incremented. The corresponding interferograms can be described as:

**Figure 1.**
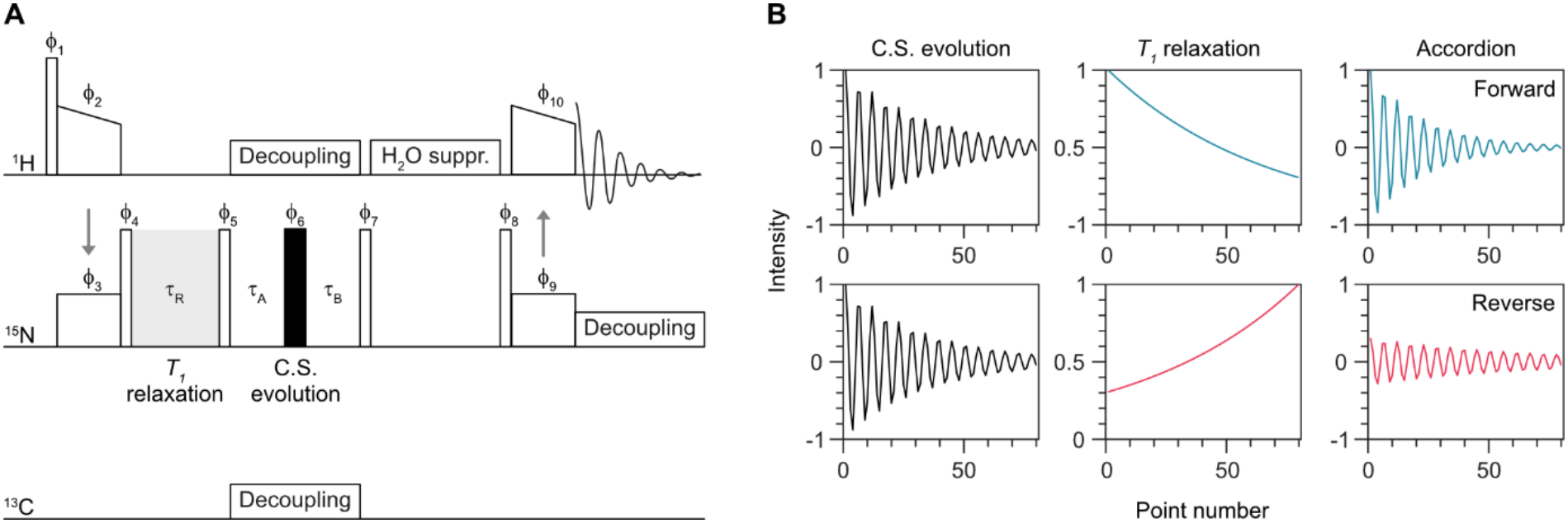
Pulse sequence for ^15^N R_1_ measurements and illustration of decay functions. (A) 2D (H)NH pulse sequence for the determination of ^15^N R_1_ relaxation rate constants. In the conventional approach, a single duration of the relaxation delay (τ_R_) is chosen for each 2D experiment. In the accordion approach, τ_R_ is changed together with the delays for chemical shift evolution. This pulse sequence employs constant time acquisition for the chemical shift evolution period, so that the sum of the delays (τ_A_ and τ_B_) is unchanged during the experiment, τ_A_ is incremented with 0.5×Δt and τ_B_ is decremented with 0.5×Δt. (B) Simulated decay functions with intensities plotted as a function of the point number. The first column (black) shows interferograms for chemical shift evolution. The second column shows T_1_ relaxation curves for forward (blue, top) and reverse (red, bottom) sampling. The third column shows interferograms for forward (blue, top) and reverse (red, bottom) accordion experiments. In the forward accordion experiment, τ_R_ starts at the shortest relaxation delay and is incremented with κ×Δt. In the reverse accordion experiment, τ_R_ starts at the longest relaxation delay and is decremented with κ×Δt. The simulations were performed for a single resonance with the following parameters (see equations 1 and 2): R* = 50 s^-1^, ω = 1900 rad s^-1^, Δt = 600 μs, κ = 500, R_1_ = 0.05 s^-1^, n = 80. The phases in the pulse sequence (A) are: ϕ_1_ = 02, ϕ_2_ = 3, ϕ_3_ = 0022, ϕ_4_ = 1, ϕ_5_ = 3, ϕ_6_ = 2, ϕ_7_ = 1 (incremented during chemical shift evolution), ϕ_8_ = 1111 3333, ϕ_9_ = 0, ϕ_10_ = 0000 0000 2222 2222, receiver phase = 0220 2002 2002 0220, with 0 corresponding to x, 1 to y, 2 to -x and 3 to -y. Narrow open bars represent 90 degree pulses, the broad black bar represents a 180 degree pulse, arrows indicate magnetization transfers using ramped cross-polarization. C.S = chemical shift.

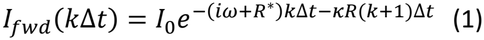

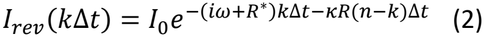

where *I* is the intensity, *ω* is the chemical shift offset, *R\** is the relaxation rate constant active during chemical shift evolution, *κ* is the accordion factor, *R* is the relaxation rate constant of interest (*R*_*1*_ or *R*_*1ρ*_), *k* runs from 0 to *n*-1 with *n* being the number of complex points, and *Δt* is the time increment for the chemical shift evolution period.

Combining *R\** and *R* into a single relaxation rate constant, *R*_*fwd*_ for the forward experiment or *R*_*rev*_ for the reverse experiment, gives:

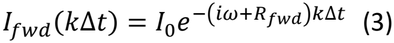

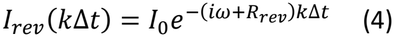

The relaxation rate constant of interest can then be extracted as:

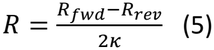

by combining the forward and reverse experiments. ^20,21^

The approach is illustrated in Figure 1B with simulated decay functions of a single ^15^N resonance. The first column shows how an interferogram may look when only the chemical shift evolution period is considered. The second column shows how the intensity of the *T*_*1*_ relaxation curve changes when forward (blue) and reverse (red) sampling is applied. The third column shows how interferograms may look when the chemical shift evolution periods are combined with the *T*_*1*_ relaxation periods in the forward (blue) and reverse (red) accordion experiments. The pulse sequence (Fig. 1A) is the same for the accordion approach as for the conventional approach, with the exception that τ_R_ is changed together with the delays for chemical shift evolution (τ_A_ and τ_B_ for constant time acquisition).

### Analysis of the decay function for interferograms

To test whether solid-state NMR interferograms can be accurately modelled as exponentially decaying sinusoids, we evaluated the decay functions for interferograms recorded on a tripeptide powder sample (MLF). The decay of magnetization during chemical shift evolution is affected by both homogenous and inhomogenous contributions. The homogenous contributions can be divided into incoherent contributions that are caused by dynamics and coherent contribution that are dominated by spin-diffusion. These give rise to a monoexponential decay function and Lorentzian line shapes. The inhomogenous contributions, which are caused by sample inhomogeneity and experimental instabilities (magnetic field, radio frequency pulses etc.) result in a Gaussian contribution to the line shape. The inhomogenous contributions can be refocused, leading to a homogenous decay rate. We incorporated a constant time acquisition period in a ^13^C detected 2D (H)NCA experiment (in the same way as shown in Fig. 1A) in order to determine the homogenous ^15^N decay rates (using equation 7, methods) for MLF (see SI Table 1). We also recorded a standard (H)NCA spectrum (Fig. 2A), extracted the interferograms and fitted them to three different equations (7, 8 and 9, see methods section) using χ^2^ minimization (equation 10, methods section) to find the best fits. Fig 2B shows the results for the methionine in MLF (see SI Fig. 1 and SI Table 1 for all results). The fits are equally good when a purely Lorentzian line shape is assumed (equation 7, pink in Fig. 2B) as when a combination of Lorentzian and Gaussian contributions is considered (equation 8, orange in Fig. 2B). Assuming a purely Gaussian line shape gives, as expected, a poor agreement with the experimental data (equation 9, red in Fig. 2B). For the fits where both homogenous and inhomogenous contributions are considered, the homogenous decay rates determined from a spectrum with constant time acquisition were given, and only the inhomogenous decay rates were fitted. These results indicate that, under the present experimental conditions, the decay functions for the ^15^N interferograms are dominated by homogenous contributions and the inhomogenous contributions can be neglected. It should therefore be possible to accurately extract relaxation rates from accordion experiments when modelling the data with exponentially decaying sinusoids, regardless of whether a constant time acquisition period is used for the ^15^N dimension or not.

**Figure 2.**
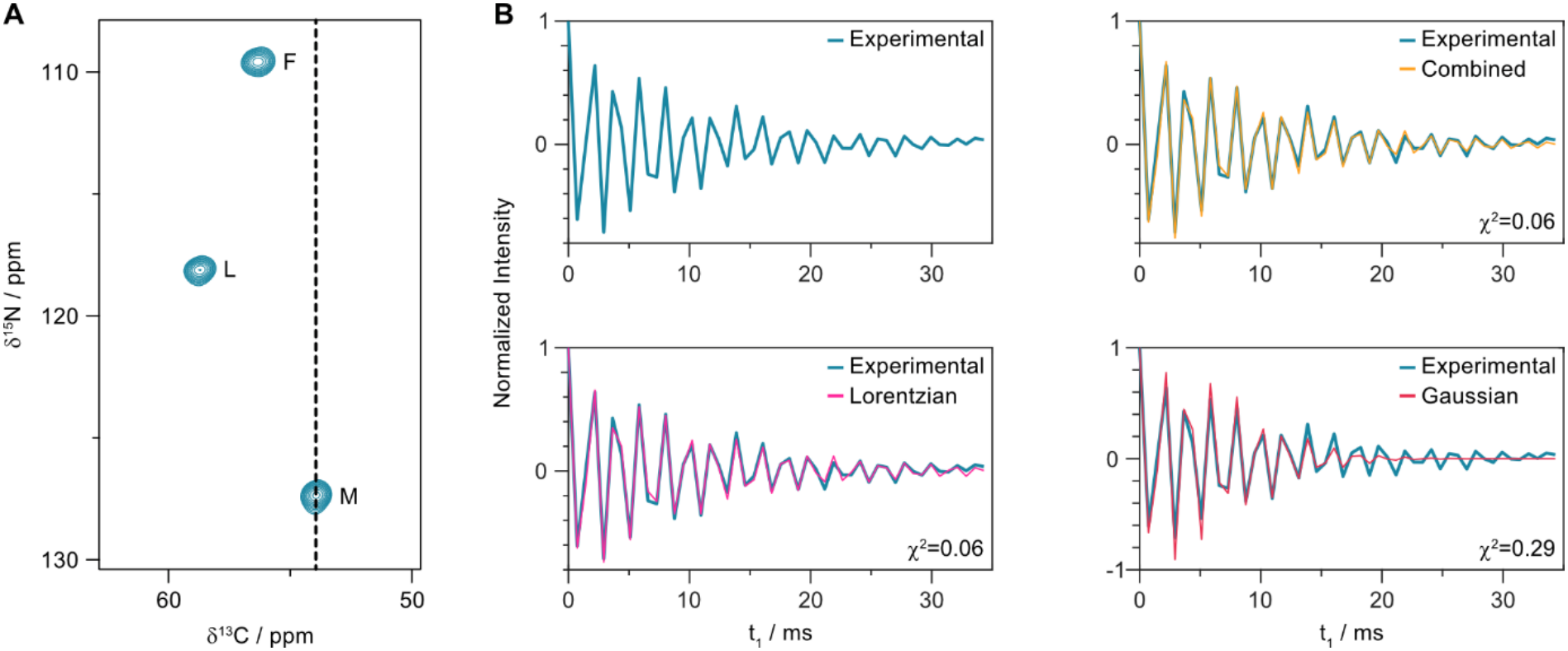
Evaluation of solid-state NMR interferograms. (A) 2D (H)NCA spectrum of a ^13^C^15^N labelled MLF powder sample. (B) Experimental and estimated interferograms for the methionine of MLF. The experimental interferogram is shown as a blue line. The fit assuming a purely Lorentzian line shape (bottom left) is shown as a pink line, the fit assuming a mix of Lorentzian and Gaussian line shape is shown as an orange line (top right) and the fit assuming a purely Gaussian fit is shown as a red line (bottom right). The final values from the χ^2^ minimizations of the fits are indicated in (B).

### 2D and 3D accordion experiments for ^15^N *R*_*1ρ*_

We then moved on to relaxation measurements on a protein model system. Figure 3 shows ^15^N *R*_*1ρ*_ experiments recorded on 100% H_2_O back-exchanged ^2^H^13^C^15^N labelled microcrystalline SH3. A nutation frequency of 3 kHz was used for the spin-lock on the ^15^N channel. Such a low nutation frequency will not suppress the exchange contributions to *R*_*1ρ*_ sufficiently, but this was chosen in order to have more variation in the measured relaxation rates so that the accordion approach can be evaluated better. Figure 3A shows a 2D (H)NH spectrum recorded with forward accordion. All peaks that were considered in the analysis are indicated in the spectrum. Side-chain NH groups, overlapping peaks, and peaks with insufficient sensitivity were excluded for a reliable comparison between the different approaches. Figure 3B shows the experimental interferogram (blue line) used to determine the *R*_*fwd*_ rate for residue V53 of SH3 (indicated with a dotted line in Fig. 3A) and the estimated interferogram (red line). This is one of the most crowded columns in the 2D (H)NH spectrum and contains contributions from seven resonances (the corresponding peaks are shown in Fig. 3B, bottom panel). Figure 3C shows a comparison of the *R*_*1ρ*_ rates determined using the accordion approach (blue bars) and the conventional approach (orange bars). The comparison shows that the same results can be obtained using only two spectra instead of ten, i.e., a time saving factor of 5. The average peak intensities of the two spectra recorded using the accordion approach and the ten spectra recorded using the conventional approach are very similar (SI Fig. 2), with a slightly higher intensity for the spectra used in the conventional approach (ca 5%).

**Figure 3.**
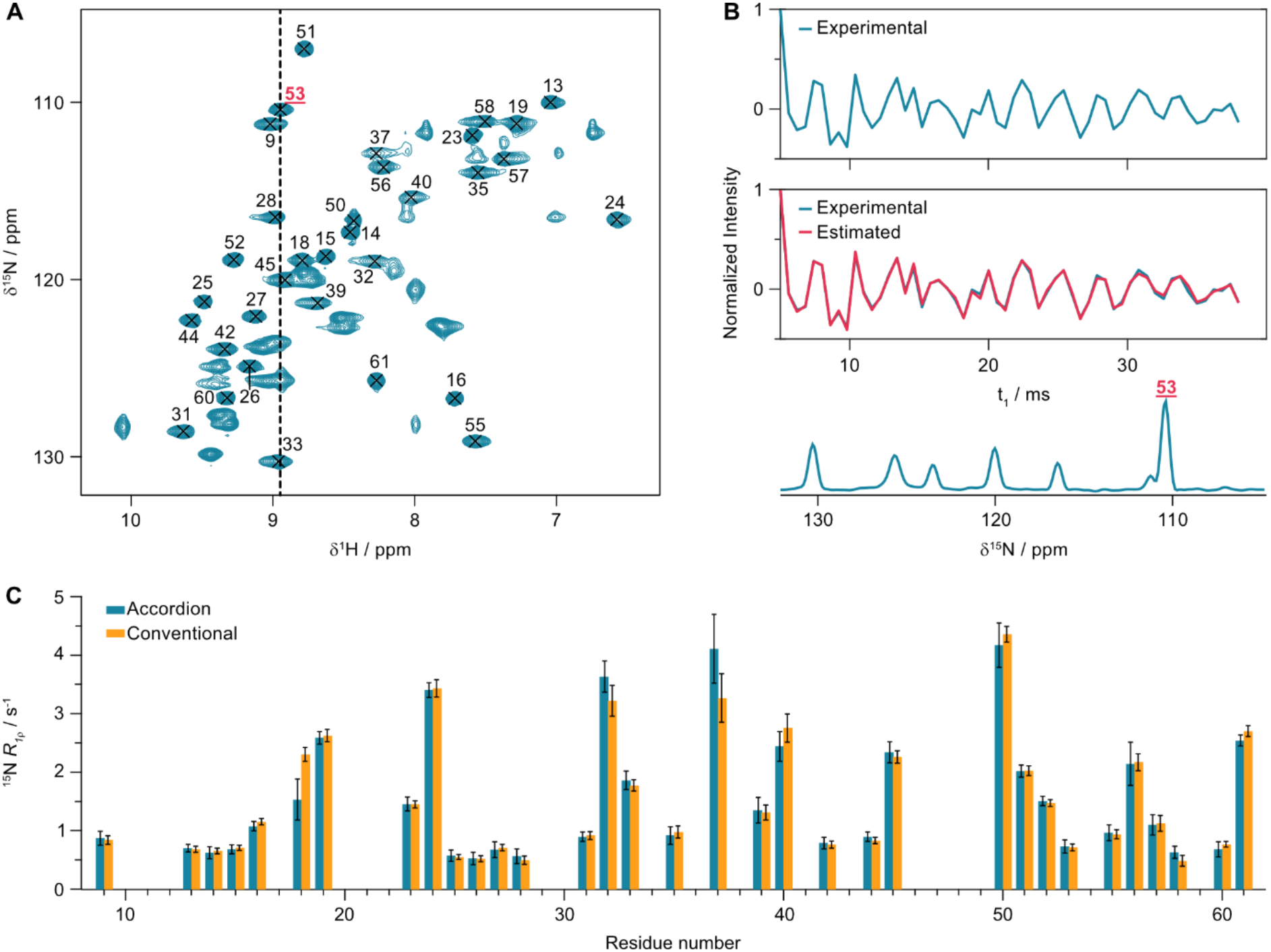
^15^N R_1ρ_ measurements on SH3 recorded with a spinlock nutation frequency of 3 kHz. (A) ^1^H detected 2D (H)NH forward accordion spectrum with all peaks considered in the analysis labelled. (B) Experimental (blue) and estimated (red) interferograms for the indirectly detected ^15^N dimension, taken from the column indicated with a dashed line in the spectrum in (A). This interferogram was used in the determination of R_1ρ_ for residue V53 (indicated in red) and contains contributions from seven resonances. The bottom panel in (B) shows the corresponding ^15^N peaks. (C) Comparison of ^15^N R_1ρ_ rates determined using the accordion approach (blue) and the standard approach (orange). A nutation frequency of 3 kHz was used for the spinlock

Although the comparison between *R*_*1ρ*_ rates determined using the accordion approach and the conventional approach showed excellent agreement (Fig. 3) and the evaluation of the interferograms of MLF (Fig. 2) showed that a Lorentzian line shape can be assumed for the purpose of fitting ^15^N interferogram, we also performed accordion *R*_*1ρ*_ measurements using constant time acquisition of the ^15^N dimension. This results in spectra with slightly lower sensitivity due to the long initial delay during the ^15^N evolution period, but slightly narrower line widths due to refocusing of the inhomogenous contributions to the decay rate during chemical shift evolution. The *R*_*1ρ*_ rates determined with constant time accordion show excellent agreement to the rates determined using standard accordion experiments and the rates determined using the conventional approach (SI Fig. 3).

For the model system, SH3, the 2D (H)NH spectra contain isolated peaks for the majority of the residues, but that is not the case for most biologically interesting systems studied by solid-state NMR. In those cases, it will be necessary to record 3D spectra in order to determine residue-specific relaxation rates, which renders the conventional approach prohibitively time-consuming. We recorded 3D hCANH spectra for ^15^N *R*_*1ρ*_ measurements with the accordion approach on SH3, and compared the results with the rates determined from 2D data. Again, the agreement between the different approaches is excellent (SI Fig. 3).

### ^15^N *R*_*1*_ measurements and accordion-NUS

While solid-state NMR measurements of ^15^N *R*_*1ρ*_ relaxation rates generally require experiments with spin-lock durations of less than 0.5s, ^15^N *R*_*1*_ measurements typically require sampling of relaxation times on the order of tens of seconds. These sampling demands make *R*_*1*_ experiments very time consuming. Site-specific ^15^N *R*_*1*_ measurements are therefore less common than ^15^N *R*_*1ρ*_ measurements in proteins by solid-state NMR.^22^ In the same way as for *R*_*1ρ*_, the accordion approach makes it possible to determine ^15^N *R*_*1*_ relaxation rates using only two spectra (SI Fig. 4). Although not strictly necessary, as gauged from the test experiments on MLF (Fig. 2) and the *R*_*1ρ*_ experiments on SH3 (SI Fig. 3), we used constant time acquisition for the *R*_*1*_ measurements (pulse sequence in Fig. 1A).

To achieve additional time savings, we also investigated the combination of NUS and accordion. Examples of results for interferograms with varying numbers of resonances and varying intensities are shown in Figure 4A and B. A detailed analysis of four peaks with 20, 30, 40, 50, 60, 70 and 80 complex points (corresponding to 25, 37.5, 50, 62.5, 75, 87.5 and 100 % sampling) is shown. Residue T24 is isolated in the ^1^H dimension and the ^15^N slice therefore only contains one peak (green in Fig. 4A). Although the peak intensity is relatively low for T24, it is possible to reconstruct the interferograms and extract *R*_*1*_ rates (green in Fig. 3B) with as little as 20 complex points. For D14 (orange in Fig. 4A and B), where four resonances are affecting the interferograms, *R*_*1*_ rates can also be determined with all tested sampling densities. The interferograms used for L61 also contain contributions from four resonances. In this case, however, the reconstruction failed when 20 and 30 points were used, but *R*_*1*_ rates could be determined when 40 or more complex points were used in the reconstructions (purple in Fig. 4A and B). Finally, the interferograms used for V53, that contain contributions from seven resonances, could be reconstructed with 30 or more complex points (pink in Fig. 4A and B). As expected, the exact number of complex points required for accurate reconstruction of the interferograms are affected by the number of resonances contributing to the interferograms and the intensities of the peaks of interest. In all cases, 40 complex points (50 % sampling) give good results. Figure 4C shows a comparison of *R*_*1*_ rates determined from fully sampled spectra (80 complex points) and 50% of the points for all residues considered in the analysis. These results show that NUS-accordion provides, at least, a time saving factor of two compared to standard accordion and a time saving factor of approximately one order of magnitude compared to the conventional approach. This is in line with previous results for accordion-NUS in liquid-state NMR.^18,19^

**Figure 4.**
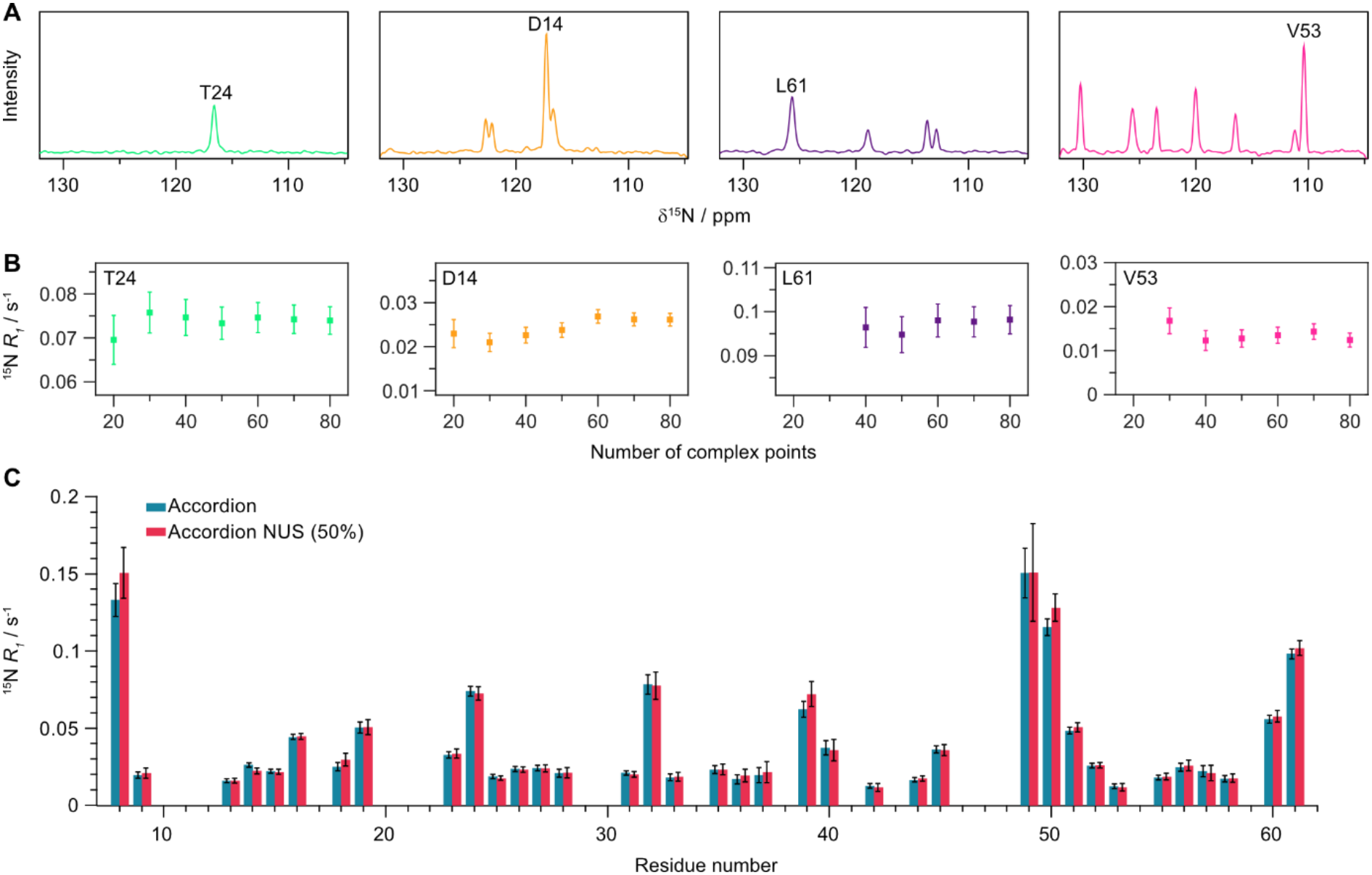
Accordion-NUS for ^15^N R_1_ determination in SH3. (A) 1D slices for the ^15^N dimension of four different columns with varying number of resonances and peak intensities. (B) ^15^N R_1_ rates determined using accordion-NUS with sampling densities varying from 20 to 80 complex points (corresponding to 25 to 100 % sampling). (C) Comparison of ^15^N R_1_ rates determined using fully sampled spectra (red bars) and 50% NUS (blue bars) for all residues available for site specific relaxation measurements.

### Application to a transmembrane ion channel

The 2D (H)NH spectrum of the transmembrane pore domain of the K^+^ selective ion channel MthK shows a broad background signal in the middle of the spectrum (gray in Fig. 5A). This feature is a result of conformational dynamics of the lower parts of the transmembrane helices, often observed in ^1^H detected solid-state NMR spectra of K^+^ channels.^23–25^ The broad background signal can be suppressed by applying a constant time evolution period for the ^15^N dimension (orange spectrum in Fig. 5A), which (in addition to refocusing the inhomogenous contributions to the decay rate) filters out resonances with short coherence life times.

**Figure 5.**
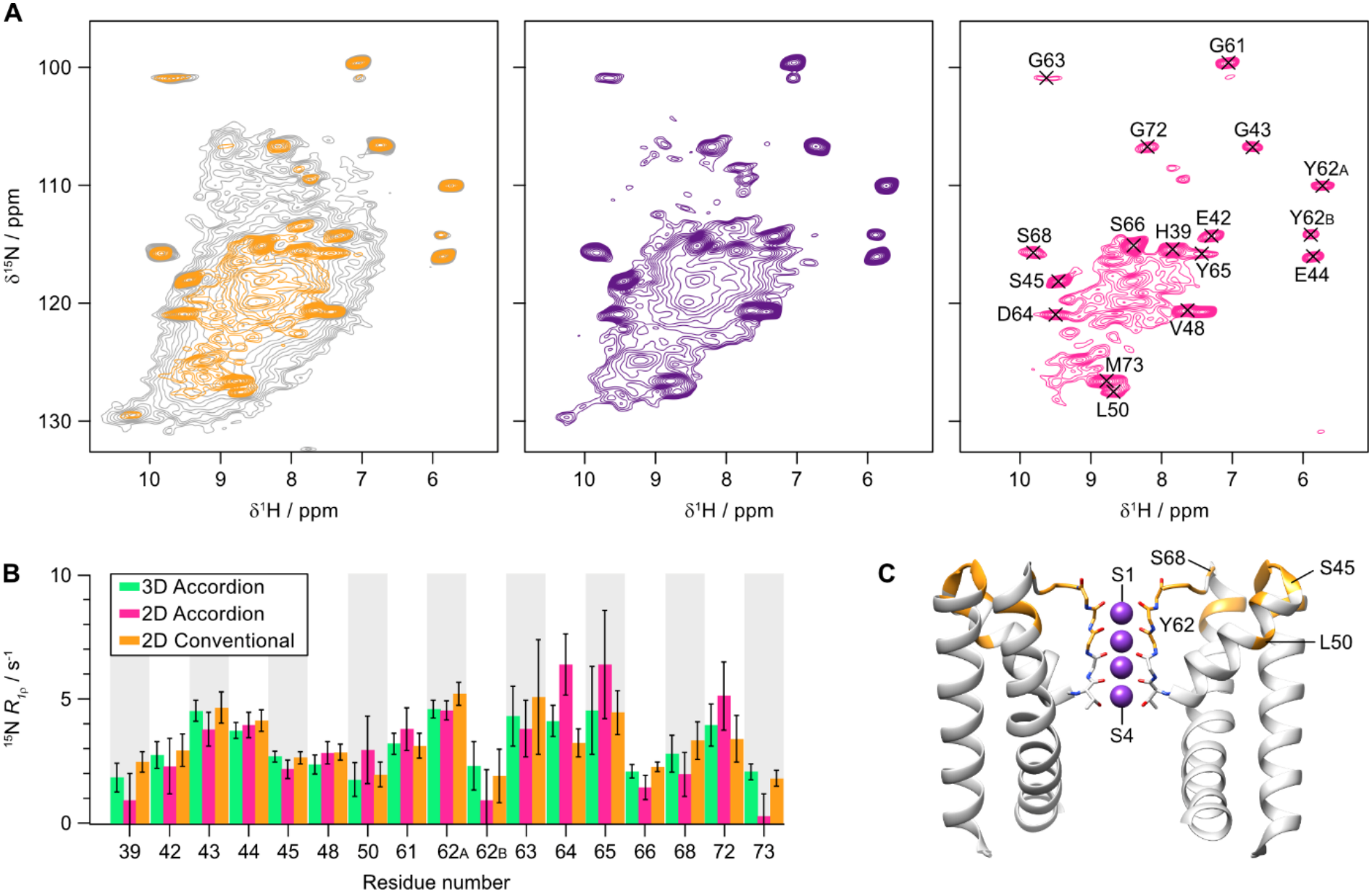
^15^N R_1ρ_ measurements on MthK pore domain recorded with a spinlock nutation frequency of 10 kHz. (A) ^1^H detected 2D (H)NH spectra. Left, overlay of standard spectra with (orange) and without (gray) constant time acquisition for the ^15^N dimension. Middle and right, forward and reverse accordion spectra with constant time acquisition for the ^15^N dimensions. All peaks considered in the analysis are labelled in the reverse accordion spectrum (right panel). (B) comparison of ^15^N R_1ρ_ rates determined using 3D (H)CANH accordion (green bars), 2D (H)NH accordion (pink bars) and the conventional approach with 9 2D (H)NH spectra (orange bars). (C) X-Ray structure of MthK pore domain (PDB ID: 3LDC) with the residues considered in this analysis labelled in orange. Purple spheres represent K^+^ ion binding sites (S1 to S4, from top to bottom). Only two opposing protomers of the homotetramer are shown for better visualization.

Figure 5B shows a comparison between *R*_*1ρ*_ rates determined with the conventional approach using nine 2D spectra (orange bars), the accordion approach using two 2D spectra (pink bars) and the accordion approach using two 3D (H)CANH spectra (green bars). The residues considered in this analysis are labelled in the 2D reverse accordion spectrum (pink in Fig. 5A) and indicated (in orange) on the crystal structure of MthK (PDB ID 3LDC) ^26^ in Fig. 5C. Just like for the model system SH3, the results show excellent agreement between rates determined using accordion and the conventional approach.

The results from the 2D accordion experiments on MthK were surprisingly good, considering the contribution of the (not completely suppressed) broad background signal to several interferograms. However, the fits were poor for a few residues with low intensity and/or potential peak overlap (e.g. H39, L50, Y62B and M73). Therefore, and due to additional peak overlaps generally seen in solid-state NMR 2D spectra, 3D spectra are more suitable for accurate determination of site-specific relaxation rates in membrane proteins and other complex biomolecular systems. In order to evaluate further time saving possibilities, we used the 3D accordion spectra for analysis of NUS data as well. Figure 6A shows the rates determined using 16, 24, 32, 40 and 48 complex points (corresponding to 33.3, 50, 66.7, 83.3 and 100 % sampling) for the ^15^N dimension of the 3D (H)CANH accordion spectra. NUS reconstruction was performed on data for all residues shown in Fig. 5, however the reconstructions failed for residues G63 and Y65 that have very low intensity in the spectra, and they are therefore not included in the analysis in Fig. 6. The determined *R*_*1ρ*_ rates agree well, within the errors, for all sampling densities (Fig. 6A). The worst results are obtained at the lowest sampling density (33.3 %) for residues with low intensity (G61 and Y62_B_) and residues with both low intensities and broad background signal appearing at the same ^13^C and ^1^H chemical shifts (H39 and L50). Figure 6B shows how the fit errors depend on the number of complex points used for the reconstructions. For many residues, the errors are not increasing much with as little as 33.3% sampling (16 complex points), compared to 100 % (48 complex points). With 24 complex points (50 % sampling), the results are very similar to the fully sampled data for all residues. The errors are increased by, on average, 40 %. With 32 complex points the errors are increased by, on average, 21 % and with 40 complex points by, on average, 10 % compared to the fully sampled data (48 complex points).

**Figure 6.**
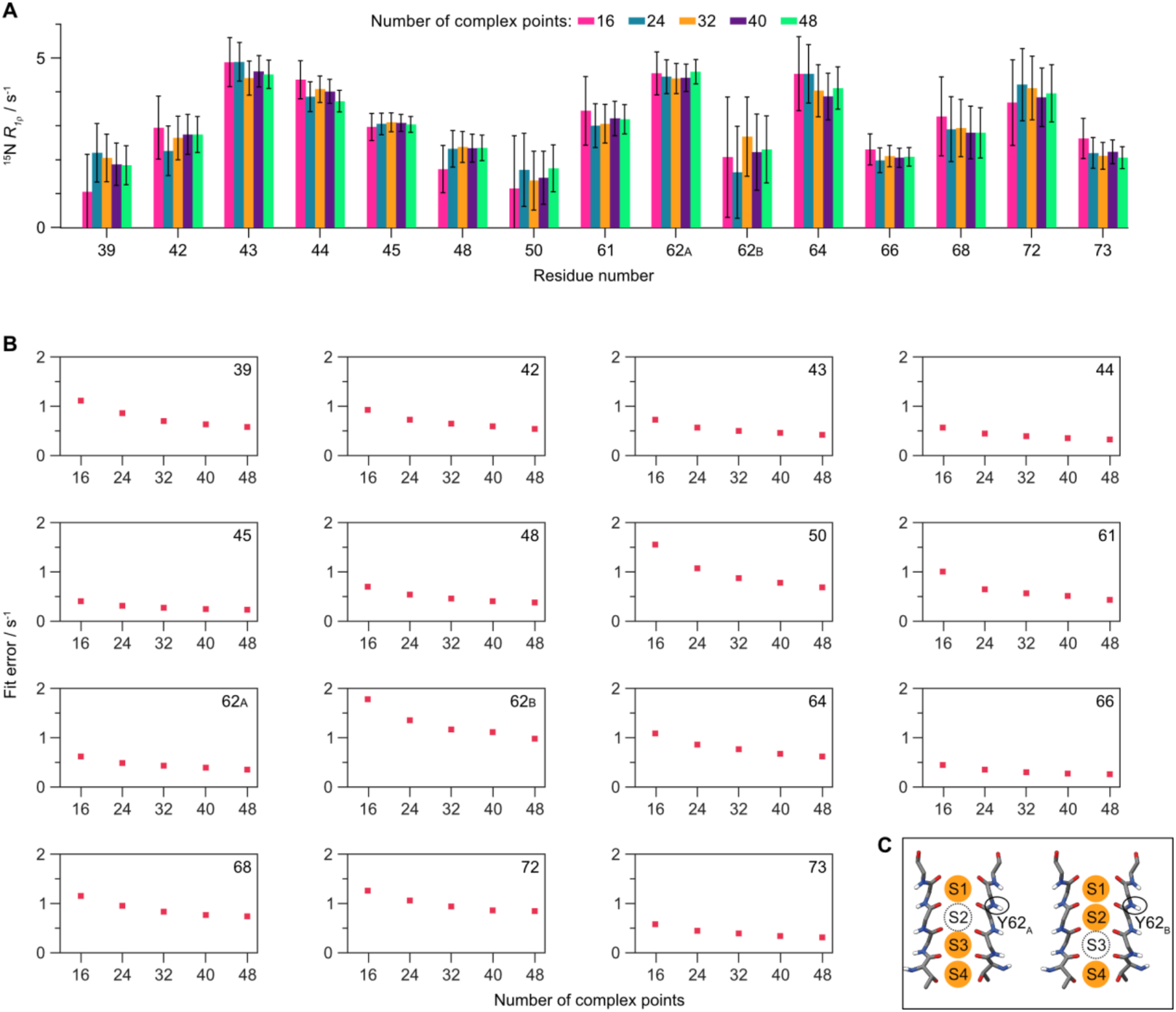
3D accordion-NUS for ^15^N R_1ρ_ determination in MthK. (A) Comparison of R_1ρ_ rates determined using 3D (H)CANH spectra with 16 to 48 complex points (corresponding to 33 to 100% sampling) for the ^15^N dimension. (B) Fit errors from the determination of R_1ρ_ rates plotted as a function of the number of complex points used in the reconstructions. (C) Ion occupancies and the corresponding conformations of residue Y62 in the selectivity filter of MthK. Orange circles represent occupied ion binding sides, empty circles represent unoccupied ion binding sites.

An interesting observation from the *R*_*1ρ*_ data on MthK is that the two different conformations of residue Y62 in the selectivity filter show different relaxation rates (Figs 5 and 6). Y62_A_ represents the conformation where the S2 ion binding site is empty, while Y62_B_ represents the conformation where the S2 ion binding site is occupied by a ^15^NH_4_ ^+^ ion as a K^+^ mimic (Fig. 6C).^23^ A likely explanation that agrees with previous solid-state NMR experiments, X-Ray crystallography data, and molecular dynamics simulations is that ion binding leads to stabilization of the selectivity filter in the K^+^ selective ion channel MthK. ^23,27–29^

## Conclusions

We have demonstrated that accordion and accordion-NUS experiments are powerful approaches for the determination of relaxation rate constants by solid-state NMR experiments. A time saving factor of approximately one order of magnitude compared to the conventional approach is routinely achieved without compromising the accuracy of the measurements. Refocusing of the inhomogenous contributions to the decay of magnetization during chemical shift evolution do not seem to be a requirement for accurate measurements of relaxation rates, but may be advantageous for protein samples with overlapping peaks or broad background signal. ^15^N *R*_*1ρ*_ rates for the ion channel MthK in a lipid bilayer were determined based on two 3D (H)CANH spectra with an experimental time of 3 days per 3D on a 600 MHz spectrometer. NUS analysis showed that the same results, with slightly increased errors, can be achieved in half of that time. Further time-savings can be reached by optimizing NUS schemes^18^ or using paramagnetic relaxation enhancements, e.g. for fast *R*_*1ρ*_ relaxation dispersion experiments^30^, where *R*_*1ρ*_ rates need to be determined at several different spin-lock frequencies. Accordion and the combination with NUS unlock the possibility to characterize the dynamics of membrane proteins and other challenging biomolecular systems for which conventional approaches lack sufficient sensitivity.

## Methods

### Sample preparation

A codon optimized DNA fragment encoding the α-spectrin Src-homology 3 (SH3) domain (P07751|965-1025) of chicken brain was synthesized into a pET3d vector by BioCat GmbH (Heidelberg, Germany) and used to transform *E. coli* Bl21(DE3) cells. A 200 ml fully protonated pre-culture was centrifuged and bacteria were resuspended in 2 L of fully deuterated, ^13^C and ^15^N labeled M9 Media to reach an initial OD600 of 0.25. This culture was then incubated at 37°C until the OD600 reached 0.8, after which the temperature was reduced to 20 °C and protein overexpression was induced by the addition of 1mM IPTG. Bacteria were collected the next day by centrifugation and stored at -80°C until purification.

Bacterial pellets were resuspended in lysis buffer (20 mM Tris pH 8.0, 5 mM MgCl2) and lysed using a high-pressure homogenizer (microfluidizer) at 15.000 psi. The lysate was cleared by centrifugation and loaded onto a Q Sepharose™ Fast Flow ion-exchange resin (GE Healthcare) preequilibrated with 50 mM Tris (pH 8.0). SH3 was eluted by gradually increasing the salt concentration to 120 mM NaCl. The sample was then lyophilized and dissolved in 6M Guanidine-HCl to facilitate 100% reprotonation on all labile sides. Further purification was performed by size-exclusion chromatography using a HiLoad 26/600 Superdex 75pg column (GE Healthcare) which was equilibrated with 20mM Citric Acid, 100 mM NaCl, 1mM EDTA. Purified SH3 was desalted against acidic water (pH 3.5, supplemented with 0.02% NaN3) and lyophilized to complete dryness.

25 mg of purified SH3 was dissolved in 2.5 ml H2O, to which an equal volume of a 200 mM (NH4)2SO4 solution was added. To induce crystallisation, the pH of was then shifted to pH 7.5–8.5 in an NH3 atmosphere. Microcrystals were sedimented the next day by ultracentrifugation (100.000 rcf) and packed into a 1.3 mm MAS rotor (Bruker Biospin). 0.2 μl of a saturated solution of 2,2-Dimethyl-2-silapentane-5-sulfonate (DSS) in D_2_0 was added to the rotor before closing.

The ^2^H^13^C^15^N labelled sample of MthK pore domain in soy phospholipids (asolectin) that was used in this study was prepared for a previous publication, where a detailed description is provided.^23^ The sample buffer was 100 mM ^15^NH_4_Cl, 100 mM CaCl_2_, 20 mM Tris, pH 8.

### Solid-state NMR

All experiments were performed on a 600 MHz wide bore spectrometer (Bruker), equipped with a 1.3 mm triple resonance (HXY) probe (Bruker Biospin) operating at 55 kHz magic angle spinning. The sample temperature of the protein samples was estimated to ca 21 °C from the chemical shift of the water peak, referenced internally (SH3) or externally (MthK) to DSS.

(H)NCA spectra of MLF were recorded using a sensitivity-enhanced experiment with Echo-Antiecho for the indirectly detected N dimension. Cross polarization (CP)^31^ was used for the H-N magnetization transfer step and simple preservation of equivalent pathways spectroscopy (SPEPS)^32^ for the N-CA transfer.

2D (H)NH spectra were recorded for both accordion and conventional relaxation experiments for SH3 and MthK. CP was used for H-N and N-H magnetization transfers. 3D (H)CANH accordion spectra were recorded using single sensitivity-enhanced experiments.^32^ CP was used for H-C magnetization transfers, transverse mixing optimal control pulses (TROP)^33^ for CA-N and CP for N-H. The 3D spectra were recorded with Echo-Antiecho for the CA dimension and States-TPPI for the N dimension. The CA dimension was converted to States, as described previously^32^ before data processing. Water suppression was achieved using MISSISSIPPI^34^ (3D spectra) or a with a spoil pulse followed by a pulse train^35^ (2D spectra). Nutation frequencies of 3 kHz and 10 kHz were used for the spin-lock pulses for the *R*_*1ρ*_ experiments on SH3 and MthK, respectively. More experimental details and the durations of the experiments are given in SI tables 2 and 3.

The spectra were processed using nmrPipe.^36^ For analysis of accordion data, the directly detected ^1^H dimension of 2D (H)NH spectra was Fourier transformed. For 3D (H)CANH spectra the directly detected ^1^H dimensions and indirectly detected ^13^CA dimensions were Fourier transformed before analysis. Spectra were visualized using ccpNMR v.3 ^37^ for preparation of illustrations.

### Data analysis

To determine *R*_*fwd*_ and *R*_*rev*_, we used damped super-resolution estimator (DSURE)^38^ to model interferograms:

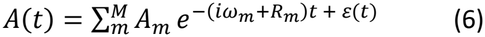

where *A(t)* is the amplitude of the interferogram at the time point *t, A*_*m*_, *ω*_*m*_ and *R*_*m*_ are the amplitude, frequency and decay rate constants (*R*_*fwd*_ or *R*_*rev*_) of the *m*th signal, respectively, *ε(t)* is additive noise.

The sum runs over all *M* signals identified in each interferogram. In cases where an interferogram has increasing intensity over time, which may occur in reverse accordion experiments, the time domain data is inverted and complex conjugated before data modelling using DSURE. The relaxation rates (*R*_*1*_ or *R*_*1ρ*_), were calculated as the sum of *R*_*fwd*_ and *R*_*rev*_ divided by 2 times the accordion factor (*κ*). Note that for interferograms with increasing intensity over time the relaxation rate of interest is calculated as the difference between *R*_*fwd*_ and *R*_*rev*_ divided by 2 times *κ*. The individual errors for *R*_*fw*_ and *R*_*rev*_ were obtained by minimizing the Cramér-Rao lower bound^39^ of the variances of the estimated rates as described previously for liquid-state NMR.^18,19^ These were summed and dived by divided by 2 times *κ* to obtain fit errors for *R*_*1*_ or *R*_*1ρ*_.

For the conventional approach, peak intensities were extracted from 9-10 2D (H)NH spectra using ccpNMR v.3, and fitted to a monoexponential decay function using MatLab. Fit errors were estimated using Monte Carlo, where a random number between 0 and 1 was generated for each iteration (in total 500), multiplied with the intensity of the noise (extracted from the spectra) and added to the recalculated peak intensities. Two times the standard deviation of the determined relaxation rates was used as the final errors.

The interferograms extracted from the (H)NCA spectrum of MLF were fitted to three different equations (using MatLab) to evaluate the decay functions. Equation 7 is assuming a purely Lorentzian line shape:

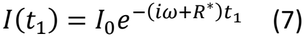

Equation 8 is considering a combination of Lorentzian and Gaussian line shapes:

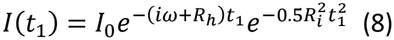

Equation 9 is assuming a purely Gaussian line shape:

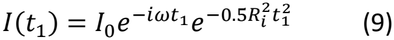

where *I* is the intensity, *ω* is the chemical shift offset, *t*_*1*_ is the time for chemical shift evolution, *R\**, *R*_*h*_ and *R*_*i*_ represent any contributions, homogenous contributions and inhomogenous contributions to the decay of magnetization during chemical shift evolution, respectively. *R*_*h*_ was determined from a 2D (H)NCA spectrum with constant time acquisition of the indirectly detected ^15^N dimension.

Best fits for *R\** for equation (7) and *R*_*i*_ for equations (8) and (9) were obtained by minimizing the χ^2^ target function:

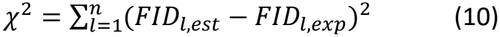

Where *FID*_*est*_ and *FID*_*exp*_ are the estimated and experimental interferograms, respectively. The sum runs from *l*=1 to *n* number of complex points (*n*=48). Only the real components of the interferograms were considered for this analysis.

## Acknowledgements

This work was supported by the Leibniz-Forschungsinstitut für Molekulare Pharmakologie (FMP) and the Knut and Alice Wallenberg Foundation (KAW 2022.0085). We acknowledge support from SwedNMR. We thank Dagmar Michl for expert technical assistance.

