## Supplementary information for "Efficient solid-state NMR experiments for the determination of relaxation rate constants in proteins"

*Corresponding author. Email: oester@fmp-berlin.de

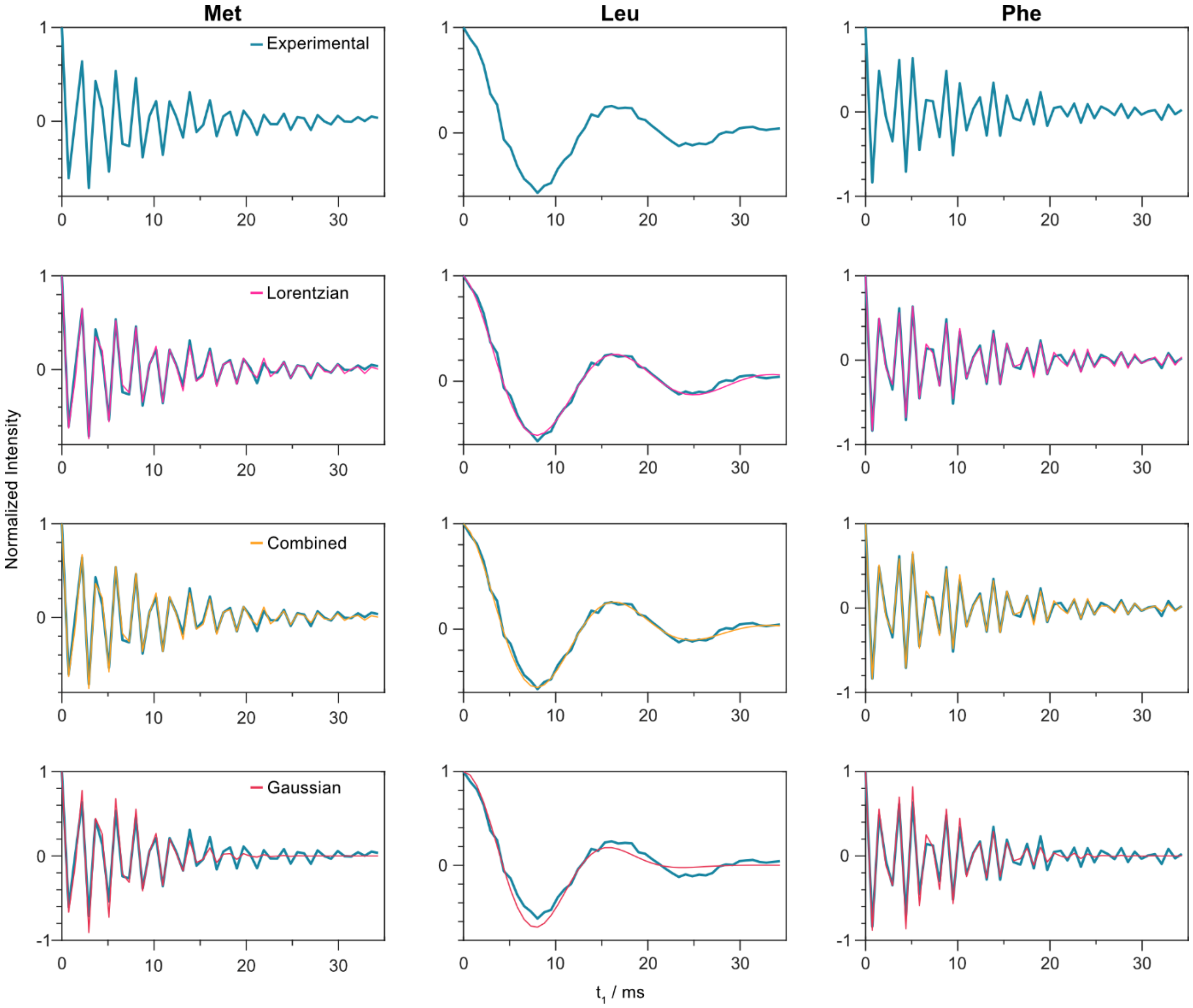


*Figure S1. Evaluation of solid-state NMR interferograms. Experimental and estimated interferograms for the methionine (left), leucine (middle) and phenylalanine (right) of a tripeptide powder sample (MLF). The experimental interferograms are shown as blue lines. The fits assuming purely Lorentzian line shapes are shown as pink lines (second row), the fits assuming a mix of Lorentzian and Gaussian line shapes are shown as orange lines (third row) and the fit assuming purely Gaussian line shapes are shown as red lines (bottom row).*

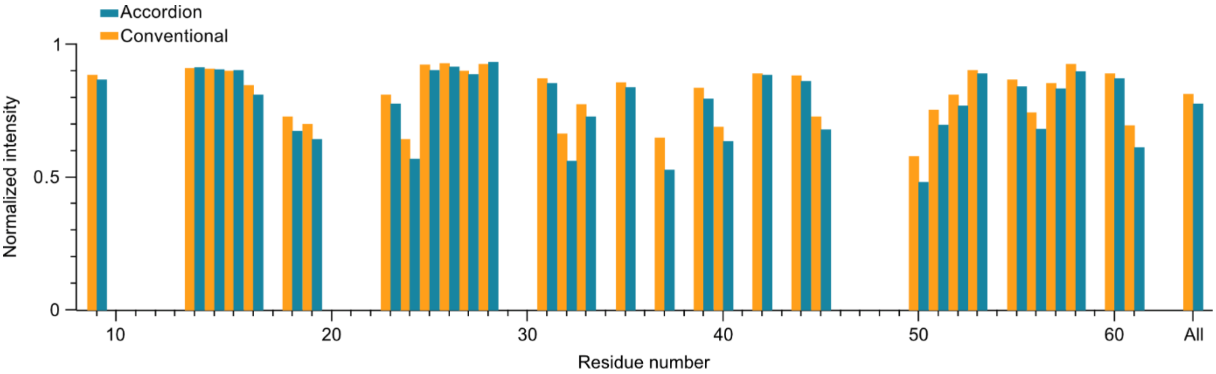


*Figure S2. Comparison of average peak intensities in spectra used for 15N $R_{1\rho}$ relaxation measurements. The blue bars correspond to the average intensity of the two spectra used for the accordion approach. The orange bars represent the average intensity of the ten spectra used for the conventional approach.*

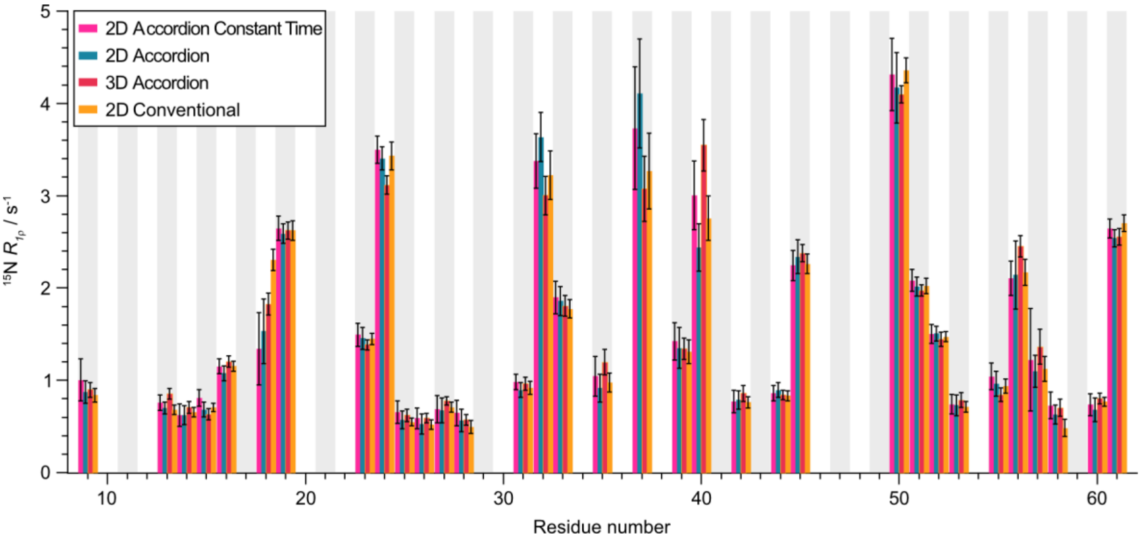


*Figure S3. Comparison of 15N $R_{1\rho}$ rates determined using different approaches. Pink bars represent rates determined using 2D (H)NH accordion with constant time acquisition for the $^{15}N$ dimension. Blue bars represent rates determined using 2D (H)NH accordion. Red bars represent rates determined using 3D (H)CANH accordion. Orange bars represent rates determined using the conventional approach with ten 2D (H)NH spectra.*

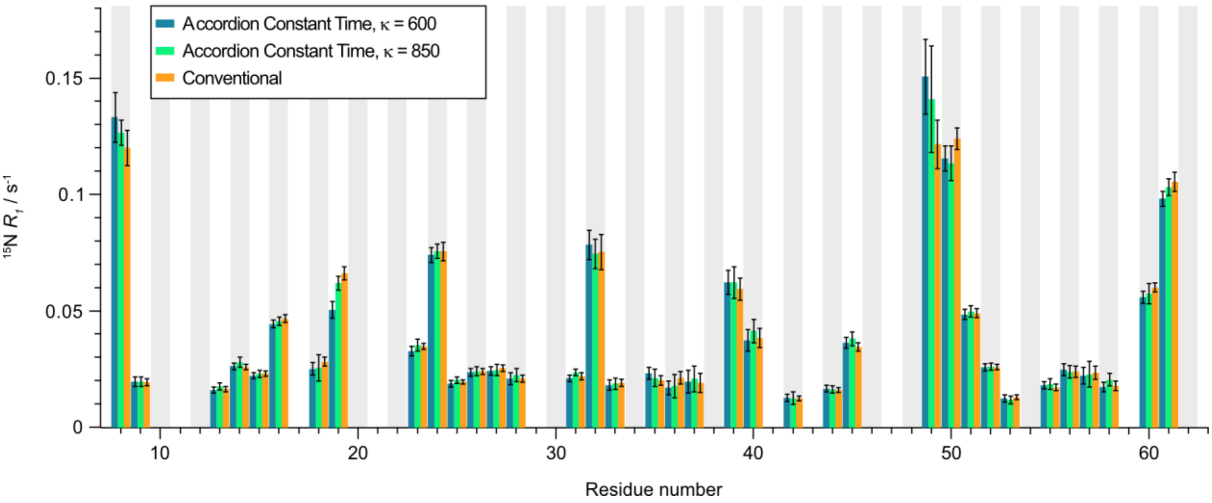


*Figure S4. Comparison of 15N $R_1$ rates determined using different approaches. Blue and green bars represent rates determined using 2D (H)NH accordion with constant time acquisition for the $^{15}N$ dimension and different values for the accordion constant $\kappa$ (600 – blue, 850 – green). Orange bars represent rates determined using the conventional approach with ten 2D (H)NH spectra.*

*Table S1. Decay rates ($s^{-1}$) for the $^{15}N$ chemical shifts evolution period for MLF determined using different equations. The homogenous decay rate ($R_h$) was determined from a 2D (H)NCA spectrum recorded with constant time acquisition for the $^{15}N$ dimension. The other decay rates were determined from a standard 2D (H)NCA spectrum. The different equations used are described in the methods part of the main manuscript.*

| Decay Rate | Equation | Met | Leu | Phe |
| --- | --- | --- | --- | --- |
| $R_h$ | 7 | 84.8 | 70.6 | 69.1 |
| $R^*$ | 7 | 96.4 | 81.3 | 82.1 |
| $R_i$ | 8 | 37.3 | 36.4 | 39.9 |
| $R_i$ | 9 | 132.0 | 111.5 | 112.5 |

*Table S2. Acquisition parameters for all 2D experiments used in this study. The same parameters were used for accordion and conventional relaxation experiments. For accordion $R_1$ measurements on SH3, experiments with two different values of the accordion constant ($\kappa$) were recorded. The parameters that are differing from the rest in the experiments with $\kappa$=600 are indicated with *.*

| Sample | MLF | SH3 | MthK |
| --- | --- | --- | --- |
| Experiment | (H)NCA | (H)NH | (H)NH |
| Number of scans per 2D | 16 | 8 | 32 |
| Recycle delay (s) | 1.5 | 2.5 | 1 |
| Acquisition time direct dimension (ms) | 15 | 42.6 | 30 |
| Acquisition time $^{15}N$ dimension (ms) | 35 | 33.6 (48*) | 25.2 |
| Number of complex points $^{15}N$ dimension | 48 | 56 (80*) | 56 |
| Spectral width $^{15}N$ dimension (ppm/Hz) | 22.5 / 1370 | 27.4 / 1666.67 | 36.5 / 2222.22 |
| Relaxation parameters | - | | |
| $T_1$ delays for conventional approach (s) | - | 0.1, 0.5, 1.5, 3, 5, 8, 11.5, 16, 22, 28 | - |
| Accordion constant $\kappa$ for $R_1$ | - | 850 (600*) | - |
| Nutation frequency for $R_{1\rho}$ spin-lock (kHz) | | 3 | 10 |
| Spin-lock durations for conventional approach (ms) | - | 4, 15, 30, 60, 100, 150, 200, 300, 350, 400 | 3, 15, 35, 60, 100, 150, 200, 250, 300 |
| Accordion constant $\kappa$ for $R_{1\rho}$ | - | 12 | 10 |
| Total experimental time conventional $R_1$ (h) | - | 35.5 | - |
| Total experimental time accordion $R_1$ (h) | - | 8.4 (12.2*) | - |
| Total experimental time conventional $R_{1\rho}$ (h) | - | 8.3 | 14.7 |
| Total experimental time accordion $R_{1\rho}$ (h) | - | 1.7 | 3.3 |

*Table S3. Acquisition parameters and durations for the 3D accordion experiments.*

| Sample | SH3 | MthK |
| --- | --- | --- |
| Experiment | (H)CANH | (H)CANH |
| Number of scans per 3D | 8 | 32 |
| Recycle delay (s) | 2.5 | 1 |
| Acquisition time direct dimension (ms) | 42.6 | 30 |
| Acquisition time $^{13}C$ dimension (ms) | 5.5 | 5.5 |
| Number of complex points $^{13}C$ dimension | 20 | 24 |
| Spectral width $^{13}C$ dimension (ppm/Hz) | 24.1 / 3636.36 | 28.8 / 4347.8 |
| Acquisition time $^{15}N$ dimension (ms) | 33.6 | 25.2 |
| Number of complex points $^{15}N$ dimension | 56 | 48 |
| Spectral width $^{15}N$ dimension (ppm/Hz) | 27.4 / 1666.67 | 34.3 / 2083.33 |
| Relaxation parameters | | |
| Nutation frequency for $R_{1\rho}$ spin-lock (kHz) | 3 | 10 |
| Accordion constant $\kappa$ for $R_{1\rho}$ | 12 | 14 |
| Total experimental time accordion $R_{1\rho}$ (h) | 67.3 | 141.7 |
